# scAI Scientist: A Verification-Gated AI Scientist for Autonomous Rare Cell State Discovery in Single-Cell Biology

**DOI:** 10.64898/2026.12.03.770868

**Authors:** Vaibhava Lakshmi Ravideshik, Manolis Kellis

## Abstract

Existing AI scientist systems reason from scientific literature to generate hypotheses, but lack the ability to ground their findings in primary biological data. We present scAI Scientist, the first data-native AI scientist for single-cell RNA-seq biology. Given a plain English research question, scAI Scientist autonomously retrieves disease-relevant single-cell data, identifies rare disease-enriched cell clusters through statistically rigorous detection, and enters an iterative hypothesis-oracle-verification loop that refines biological hypotheses until convergence. The core contribution is a verification-gated loop: hypotheses cannot advance without passing a multi-component verification score that combines literature novelty, cluster rarity, hypothesis specificity, and falsifiability. Tested across 20 disease contexts spanning oncology, autoimmune, neurodegenerative, fibrotic, and metabolic disease, the system analyzed 83 rare clusters and converged on 51 distinct findings (61.4%). The highest-scoring result overall (score 0.921) identifies a rare FOXJ1-driven motile-cilia-enriched NSCLC subpopulation with validated TF drivers FOXJ1 and RFX3 (both ≤5 papers in EGFR-TKI resistance context), which co-activate a Hedgehog-cilia signaling axis; the ciliary structural protein CFAP276 supports this axis mechanistically but is not itself a transcription factor. The axis converges on anti-apoptotic effectors. To test whether hypothesis reliability depends on the underlying LLM rather than the verification-gated architecture itself, we further compared three model backends (`gpt-oss-20b`, `gpt-4o`, and `claude-opus-4.7`) on identical inputs across the original six disease questions: TF-driver validity, checked against a curated human transcription factor reference set, ranged from 0% (`gpt-4o`) to 52.9% (`claude-opus-4.7`), with convergence rate showing no consistent relationship to either model scale or TF-driver accuracy. Unlike text-native systems such as Kosmos, which synthesize hypotheses from existing literature, scAI Scientist discovers hypotheses from transcriptomic patterns that have never appeared in any paper, grounding each claim in real gene expression evidence with an attached falsifiable experiment design.

## 1 Introduction

The emergence of AI scientist systems, autonomous agents that generate, evaluate, and iterate on scientific hypotheses, represents a significant advance in accelerating research. Systems such as Kosmos [7], FutureHouse [9], Sakana AI Scientist [6], and Google Co-Scientist [2] have demonstrated the ability to synthesize literature, propose experiments, and generate scientific narratives with minimal human intervention.

However, existing AI scientists share a fundamental limitation: they reason from text, synthesizing literature (Kosmos), generating domain-specific workflows (Sakana), or proposing designs without execution (Google Co-Scientist). None can read primary biological data, discover novel patterns within it, and generate hypotheses grounded in direct empirical observations that have never appeared in any publication.

This gap is particularly acute in single-cell biology. The past decade has produced an explosion of single-cell RNA-seq (scRNA-seq) atlases containing tens of millions of cells across hundreds of diseases and tissues [14]. These datasets contain rare cell populations, comprising as little as 0.1% of cells, whose biological significance remains entirely uncharacterized. Discovering these populations, characterizing their transcriptional programs, and generating testable mechanistic hypotheses requires the simultaneous integration of statistical analysis, biological domain knowledge, and literature synthesis: precisely the multi-step reasoning an AI scientist is designed to perform.

We present scAI Scientist, a verification-gated AI scientist for autonomous rare cell state discovery in single-cell biology. scAI Scientist operates on a plain English research question and autonomously executes a pipeline consisting of six conceptual stages: (1) question parsing, (2) data retrieval from the CELLxGENE census, (3) preprocessing and clustering, (4) rare cluster detection, (5) an iterative hypothesis-oracle-verification loop, and (6) experiment design output. These six stages are implemented as eight computational modules organized into three phases: Phase 1 (data acquisition) handles stages 1–3, Phase 2 (observation) executes stage 4, and Phase 3 (hypothesis loop) implements stage 5 iteratively until convergence or maximum iterations, with stage 6 output attached to each converged hypothesis. The central contribution is the verification-gated loop: hypotheses are iteratively refined based on Literature Oracle feedback, and convergence is gated by a multi-component verification score. Hypotheses that fail to converge are flagged as requiring additional experimental evidence, preventing the system from outputting unverified claims.

We also note an important failure mode in existing systems: Kosmos [7], when operating without an Anthropic API key, silently substitutes mock logic for four of its core reasoning components: plan creation, plan review, scholar evaluation, and literature analysis, without any error or warning. This means published results from Kosmos may not be reproducible without the specific API configuration used during evaluation. scAI Scientist avoids this failure mode by using open-weight models via OpenRouter, making all reasoning components fully reproducible.

## 2 Related Work

### AI scientist systems

The emerging class of AI scientist systems represents a paradigm shift in how research is conducted [1]. Existing systems such as Sakana [6], Kosmos [7], FutureHouse [9], and Google Co-Scientist [2] operate in restricted domains (ML-only, literature synthesis, or one-shot experiment design) without iterative verification or direct data access. BioDiscoveryAgent [10] designs genetic perturbation experiments from scRNA-seq data but operates as a one-shot system without iterative refinement or convergence-based verification. CellAgent [15] similarly employs a multi-agent (Planner/Executor/Evaluator) architecture for automated scRNA-seq analysis, reporting a 92% task completion rate across benchmark datasets and outperforming established batch-correction methods (scVI, LIGER, Harmony) on standard integration metrics. Biomni [3], a general-purpose biomedical AI agent published in *Science*, integrates approximately 150 tools across 25 biomedical domains and achieves 57% average accuracy across 443 benchmark questions, with real-world validation including a gene-editing cloning protocol executed successfully by bench scientists. Unlike scAI Scientist, both CellAgent and Biomni operate over established analysis pipelines or fixed tool libraries selected per task, rather than discovering and verifying novel hypotheses directly from unlabeled primary data. scAI Scientist is the first system to combine data-native observation, iterative hypothesis refinement, and verification-gated convergence in a single autonomous loop for biology.

### Single-cell atlases and rare cell discovery

The CELLxGENE census [14] provides programmatic access to over 50 million human cells across hundreds of disease and tissue contexts, enabling systematic computational analysis at scale. Rare disease-associated cell populations, such as disease-associated microglia [4], ionocytes in cystic fibrosis [8], and drug persister cells in cancer [11], have been discovered through manual analysis by individual labs examining single datasets. These discoveries highlight the biological significance of rare cell states, yet discovery remains labor-intensive and serendipitous. No automated system has been proposed for systematic rare cell state discovery, mechanistic hypothesis generation, and verification at scale across disease contexts. Traditional approaches to rare cell identification rely on clustering and visualization methods (e.g., Leiden, UMAP) that detect statistical outliers but do not generate disease-specific hypotheses or evaluate novelty.

### Hypothesis verification and convergence criteria

In traditional biological research, hypotheses are validated through iterative cycles of experimentation and literature review. Our contribution is a computational analog: the verification-gated loop that gates hypothesis advancement on multi-component evidence (literature novelty, cluster rarity, mechanistic specificity, and falsifiability). This design ensures that the system cannot output speculation and prevents the propagation of unfounded claims; a critical safeguard for AI-assisted discovery in biology.

### Therapeutic reasoning and omics analysis systems

Medea [13] performs verification-gated, tool-grounded therapeutic reasoning across omics contexts, including cell-type-specific target nomination, synthetic lethality prediction, and immunotherapy response prediction, evaluated at scale (5,673 analyses) with statistical significance testing and experimental validation. Medea operates over pre-annotated cell type atlases and pre-specified candidate genes, reasoning discriminatively among given options. scAI Scientist instead performs unsupervised rare cell state discovery directly from raw single-cell counts, with no candidate genes or cell type labels specified in advance, and proposes novel transcription factor drivers rather than selecting among annotated candidates.

## 3 scAI Scientist

### 3.1 System Overview

scAI Scientist accepts a plain English research question as its only required input, along with API credentials for LLM access and PubMed queries. All other decisions, data source, disease term, tissue, relevant cell type, and analysis parameters, are made autonomously by the system.

The pipeline consists of eight modules organized into three phases:

**Phase 1: Data acquisition:** (1) Question Parser, (2) Data Loader, (3) Preprocessor and Clusterer.

**Phase 2: Observation:** (4) Rare Cluster Detector, (5) Differential Expression Engine.

**Phase 3: Hypothesis loop:** (6) Hypothesis Agent, (7) Literature Oracle, (8) Verification Scorer. This phase iterates until convergence or maximum iterations.

Figure 1 illustrates this three-phase pipeline and the convergence-gated hypothesis-oracle-verification loop.

**Figure 1:**
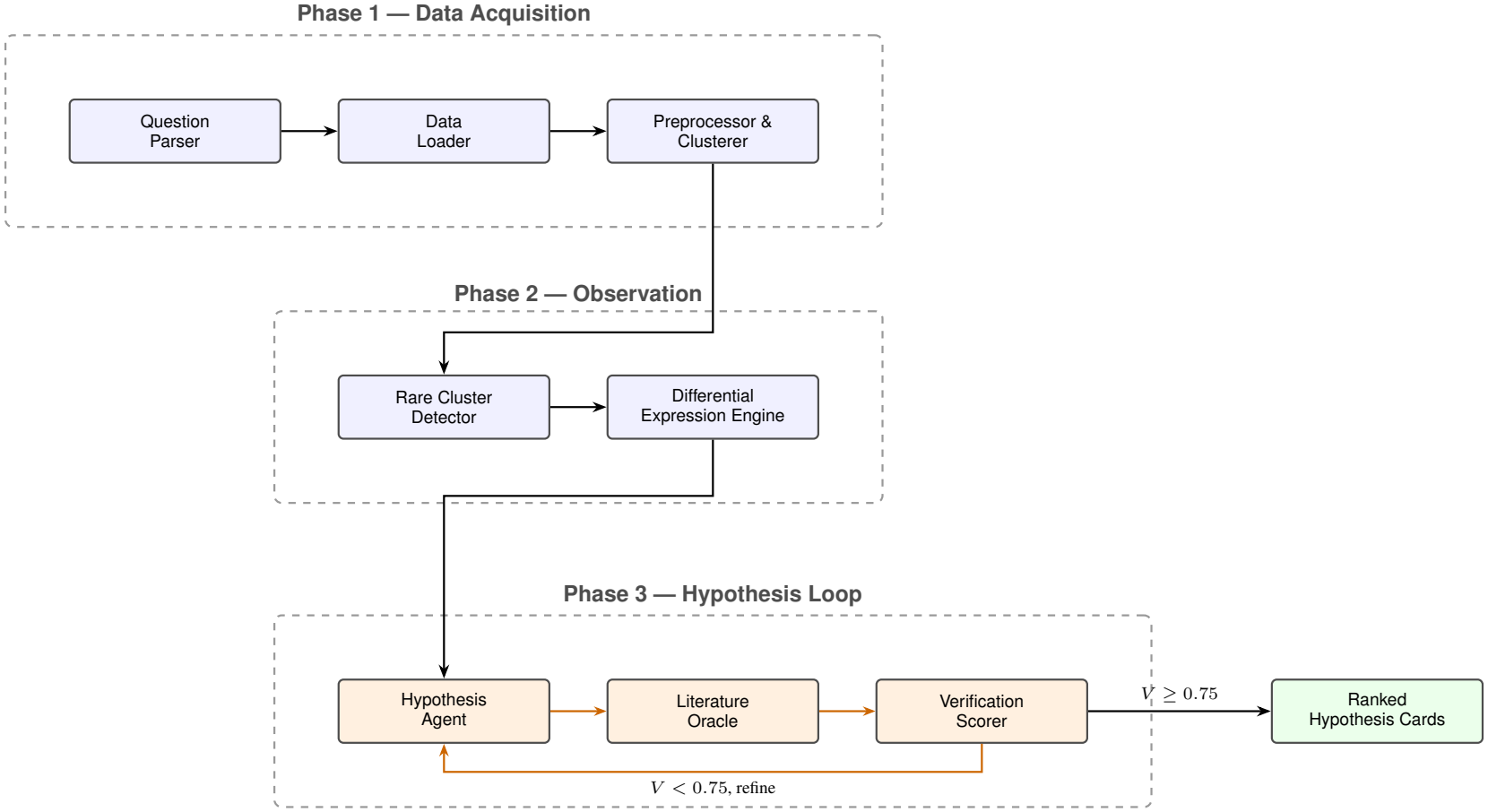
The scAI Scientist pipeline, organized into three phases across eight modules. Phase 3 iterates the hypothesis-oracle-verification cycle until the composite score *V* reaches 0.75 or the maximum iteration count is reached.

### 3.2 Question Parser

The Question Parser uses an LLM (GPT-OSS-20B via OpenRouter) to extract structured configuration from the research question. Given the question *“What rare cell states drive therapy resistance in non-small cell lung cancer?”*, the parser autonomously determines the disease term for CELLxGENE (`non-small cell lung carcinoma`), the tissue (`lung`), the cell type of interest (`malignant cell`), the biological contrast (post-treatment vs. pre-treatment), the expert role for downstream prompts (*expert cancer biologist specializing in NSCLC therapy resistance*), and the PubMed search context (`NSCLC resistance`). If the extracted CELLxGENE term returns zero cells, the system autonomously queries available disease terms in the target tissue and asks the LLM to select the correct ontology term, without human intervention.

### 3.3 Data Acquisition and Preprocessing

Data is retrieved from the CELLxGENE Discover census (version 2025-11-08) using the `cellxgene-census` Python SDK. Standard scRNA-seq preprocessing is applied: cells with fewer than 200 detected genes are removed, counts are normalized to 10,000 per cell and log-transformed, the top 3,000 highly variable genes are selected, and principal component analysis (50 components) followed by UMAP embedding is computed. Leiden clustering is performed at resolutions 0.5, 1.0, and 2.0.

### 3.4 Rare Cluster Detection

Rare clusters are defined as Leiden clusters comprising less than 2% of total cells. Among these, clusters are filtered to those where cell type annotations matching the disease-relevant cell type (extracted by the Question Parser) exceed 10% of cluster membership. Clusters are ranked by disease-relevant cell type content. If no clusters pass the keyword filter, the system falls back to the top rare clusters by size, ensuring graceful degradation rather than failure.

### 3.5 Differential Expression

For each target cluster, differentially expressed genes (DEGs) are computed using the Wilcoxon rank-sum test against all remaining cells, with Benjamini-Hochberg FDR correction. The top 50 significant DEGs (FDR *<* 0.05) per cluster are retained and formatted as structured input for the Hypothesis Agent.

### 3.6 Hypothesis Agent

The Hypothesis Agent is an LLM prompted with the research question, cluster DEG signature, cell type composition, disease context, known pathways, and, in iterations after the first, the full history of prior hypotheses and Literature Oracle results. The agent is instructed to:

1. Identify the transcriptional program suggested by the DEGs
2. Propose transcription factor (TF) drivers with known binding motifs for observed DEGs
3. Generate a mechanistically specific resistance mechanism
4. Propose a concrete falsifiable experiment
5. State an explicit falsification criterion

In refinement iterations, the agent is explicitly instructed to shift focus toward TFs identified as novel by the Literature Oracle (fewer than five papers in the disease context) and to increase mechanistic specificity. Generic statements are penalized in the prompt design.

### 3.7 Literature Oracle

For each TF driver and supporting gene proposed by the Hypothesis Agent, the Literature Oracle queries PubMed using Bio.Entrez with the query: `{gene} AND ({disease context}) AND (resistance OR therapy OR mechanism)`. Paper counts are recorded per gene. TFs with five or fewer papers in the disease context are flagged as novel and prioritized in subsequent refinement iterations. All queries are cached to avoid redundant API calls.

### 3.8 Verification Scorer

The verification score is a weighted composite of five components:

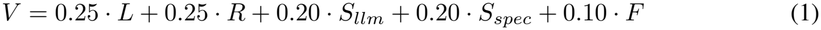

where *L* is literature novelty (fraction of proposed TFs with ≤5 papers), *R* is cluster rarity (normalized fraction of total cells, inverted), *S*_*llm*_ is a composite of LLM-reported novelty score and confidence, *S*_*spec*_ is hypothesis specificity (presence of concrete experimental keywords including CRISPRi, ChIP-seq, promoter, IC50, and others), and *F* is falsification quality (whether a concrete, runnable falsification criterion is present).

Convergence is declared when *V ≥* 0.75 for the current iteration. If *V <* 0.75 after the maximum number of iterations (default: 3), the cluster is marked as requiring further evidence and the best-scoring hypothesis is reported.

## 4 Experiments

### 4.1 Dataset

We demonstrate scAI Scientist on NSCLC using data retrieved from the CELLxGENE census [14] (disease: `non-small cell lung carcinoma`, tissue: `lung`, is_primary_data: True). The retrieved dataset contains 94,157 cells from 11 donors across multiple studies. After QC filtering and clustering at resolution 1.0, 38 clusters are identified, of which 16 are rare (*<*2% of cells) and 4 contain *>*10% malignant cells. Of these, 3 converged (verification score *≥* 0.75) and have final results reported in Section 4.2.

### 4.2 Results Across Twenty Disease Contexts

To test generalization across diverse disease contexts, we ran scAI Scientist on 20 independently-phrased research questions spanning oncology, autoimmune, neurodegenerative, fibrotic, and metabolic diseases (Table 1). The first six questions used `openai/gpt-oss-20b`; questions 7-20 used `claude-opus-4.7` (see Section 4.3 for backend details). Across all 20 runs, 83 rare clusters were analyzed and 51 converged (61.4%, verification score *≥* 0.75).

**Table 1:**
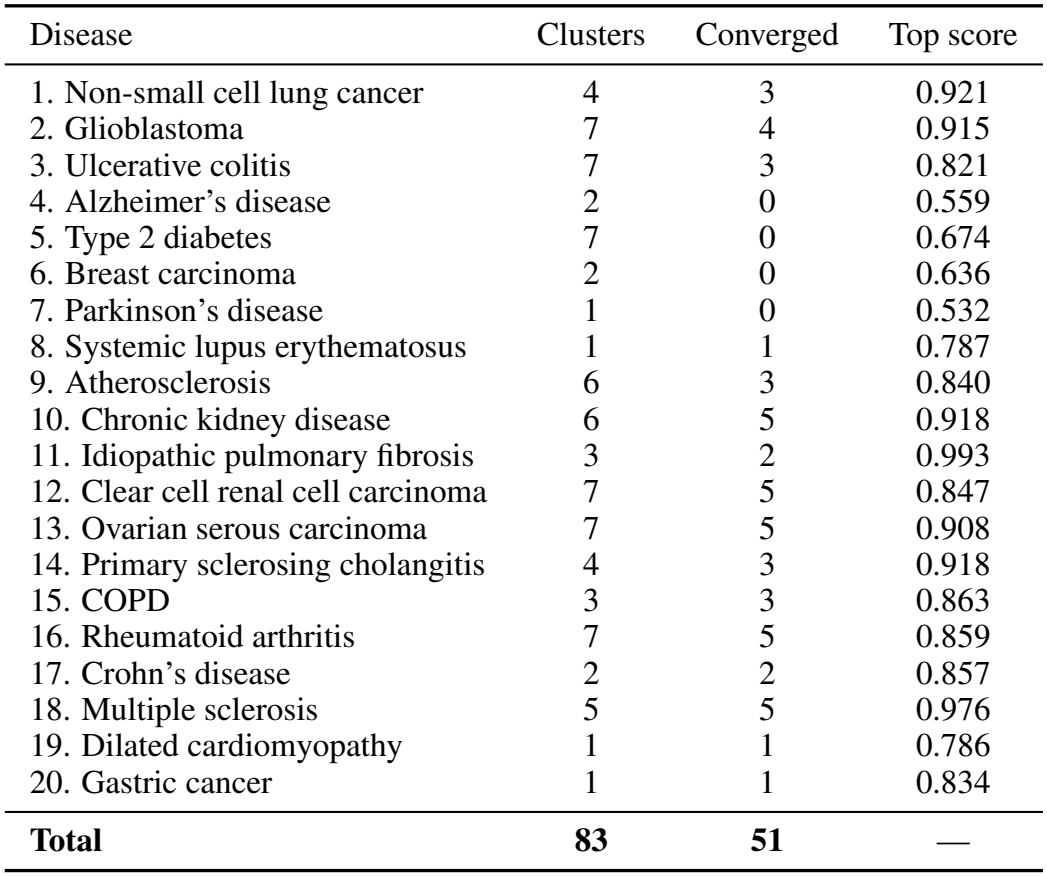
scAI Scientist results across 20 disease contexts, using claude-opus-4.7 for questions 7-20 and gpt-oss-20b for the original six questions 1-6 (see Section 4.3 for backend details).

#### Top finding: NSCLC

The highest-scoring result overall (score 0.921, cluster 40, 102 cells, 0.108% of the dataset) identifies a rare motile-cilia-enriched NSCLC subpopulation expressing a FOXJ1-driven transcriptional program. The system’s proposed regulators were FOXJ1 and RFX3 (both established transcription factors, verified against the curated human TF reference set of Lambert et al. [5]), which co-occupy the GLI1 promoter to activate a Hedgehog-cilia signaling axis. The hypothesis additionally implicated CFAP276, a ciliary axonemal protein rather than a transcription factor; we retain it here only in its structural role, consistent with the system’s own mechanistic description (stabilizing the primary cilium and enhancing SMO trafficking to the ciliary membrane), and no longer report it as a “TF driver.” This correction reflects a TF-membership validation check we added: 46 of 83 analyzed clusters across all 20 diseases (55.4

The proposed resistance mechanism converges on upregulation of the anti-apoptotic effectors BCL2L1 and MCL1 downstream of FOXJ1/RFX3-driven GLI1 activation. The proposed validation experiment is CRISPR knockdown of CFAP276 in an EGFR-mutant NSCLC line (H1975) under erlotinib treatment, with apoptosis measured by Annexin V/PI flow cytometry; testing CFAP276’s structural contribution to the resistant phenotype independent of its (corrected) regulatory classification.

Two additional NSCLC clusters converged: cluster 32 (score 0.831, 780 cells) identifies an EGFR-driven, HNF4A-activated detoxification-rich cancer-stem-like subpopulation; cluster 28 (score 0.801, 1,013 cells) identifies a luminal-progenitor-like subpopulation (S100A6/CEACAM6/KRT19-high) with an ELF3-FOXA1-KLF5-driven calcium/PI3K-AKT survival axis.

#### Independent replication

To assess whether this rare ciliated population reflects a genuine, reproducible biological signal rather than an artifact of one dataset, we performed a targeted validation of our single highest-scoring finding (NSCLC cluster 40) by applying the identical preprocessing and clustering pipeline (Section 3.3) to an independent lung adenocarcinoma cohort from the Human Lung Cell Atlas [12] (62,807 cells, 11 donors, disjoint from our original NSCLC cohort). A rare cluster (238 cells, 0.380% of the dataset) showed strong, simultaneous enrichment for our original marker set (FOXJ1, RFX3, CFAP276, TPPP3, DNAH5, DNAH11; mean log-normalized expression 0.80–3.62, versus ≤0.17 in every other rare cluster in the dataset). An unbiased differential expression analysis of this cluster independently confirmed a dominant ciliary transcriptional identity: 12 of its top 20 differentially expressed genes (adjusted *p <* 10^*−*120^ throughout) were canonical axonemal or motile-cilia structural components, including CFAP276 itself (rank 11) alongside TPPP3, TMEM190, CAPS, CFAP144, CFAP90, RSPH1, and LRRIQ1. This independent replication, obtained without any marker pre-selection bias in the differential expression step, supports the underlying rare ciliated population as a genuine, recurring biological signal rather than a dataset- or method-specific artifact, though it does not itself test the proposed therapy-resistance mechanism, and was performed for this single top-scoring finding rather than across all ten converged hypotheses. We additionally checked our two other converged NSCLC findings (cluster 32, EGFR/HNF4A; cluster 28, S100A6/CEACAM6/KRT19/ELF3/FOXA1/KLF5) against the same independent cohort using their respective marker sets. Neither showed a comparably specific match: cluster 32’s markers had no concentrated signal in any rare cluster of the independent cohort, and cluster 28’s partial multi-gene overlap was, on unbiased differential expression, dominated by general secretory/glandular epithelial markers (e.g., SFTPB, NKX2-1) rather than its original luminal-progenitor signature; neither is treated as a genuine replication. Independent replicability therefore varied substantially across the three converged NSCLC findings in this study, from one finding (cluster 40) that replicated robustly to two that did not; this pattern is discussed further in Section 5.

#### Top finding: Glioblastoma

The top-ranked glioblastoma result (score 0.915, cluster 40, 52 cells, 0.158% of the dataset) identifies a TGF-*β*/IL-10-driven, interferon-responsive malignant subpopulation. The system proposes a SMAD3/IRF1/STAT1 transcriptional cascade in which TGF-*β*-activated SMAD3 cooperates with IFN-*γ*-induced IRF1 and STAT1 to drive SEMA5B and TSPAN8 expression, remodeling the pericellular matrix to exclude CD8^+^ T cells and dampen checkpoint blockade efficacy. All three TF drivers have ≤5 papers in the immunotherapy-resistance context.

Three further glioblastoma clusters converged via distinct mechanisms: cluster 35 (0.866, TEAD4/SMAD3/SP1-driven collagen deposition excluding T cells), cluster 36 (0.838, EGR1-driven CXCL10/IL-10 immunosuppression via NF-*κ*B/STAT1), and cluster 37 (0.772, HIF1A-driven hypoxic astrocyte-like program). Only Lambert et al.-validated genes are reported as TF drivers; the remainder are retained as marker/structural context. Technical-artifact flags for other non-converged clusters (low transcriptional complexity, ribosomal-gene dominance) persist through refinement without smoothing them into confident claims.

#### Non-convergence in three disease contexts

Alzheimer’s disease, type 2 diabetes, and breast carcinoma produced no converged findings, with top scores of 0.559, 0.674, and 0.636 respectively (Table 1). These three questions initially surfaced a literature-novelty scoring defect: Semantic Scholar’s free-text relevance search returns a non-discriminating count floor (typically several hundred papers) for many unrelated genes in certain disease contexts, which was masking PubMed’s more precise boolean-search signal in the original literature-combination logic. This was corrected prior to the results reported here (PubMed is now used as the primary signal when available, rather than taking the maximum of both sources). The absence of convergence in these three cases reflects the verification gate correctly declining to endorse under-supported hypotheses once accurate novelty scoring was restored, rather than a pipeline failure; consistent with the abstention behavior described in Section 5.

#### Results across fourteen additional disease contexts

Extending beyond the original six diseases, we ran scAI Scientist (`claude-opus-4.7` backend) on 14 further independently-phrased questions spanning autoimmune, oncological, fibrotic, and other disease categories (Table 1). Convergence varied substantially by disease, from single-cluster questions with no larger cohort to interrogate (Parkinson’s disease: 0/1) to consistently convergent multi-cluster questions (multiple sclerosis: 5/5; rheumatoid arthritis: 5/7). This variation reflects both genuine biological differences in rare-state discoverability across diseases and, in single-cluster cases, the limits of the keyword-filtering step in Section 3.4 when only one cluster passes the relevance threshold. The pooled TF-validation failure rate across this extended set (Figure 2) is consistent with the rate observed in the original six diseases, reinforcing that this is a general property of the hypothesis-generation step rather than an artifact specific to any one disease context.

**Figure 2:**
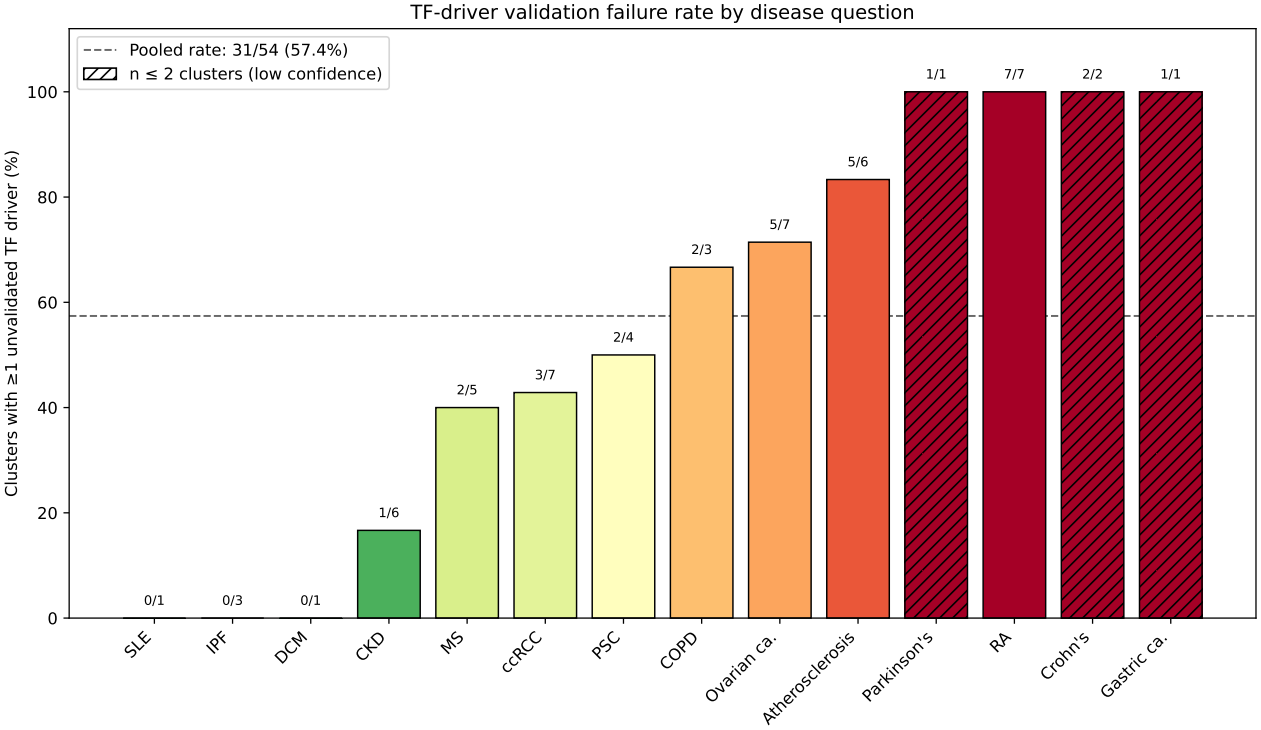
TF-driver validation failure rate by disease question, questions 7-20 (the original six-disease results, questions 1-6, are captured together with these in the pooled 46/83 statistic above). Bars sorted by failure rate; hatched bars indicate questions with *n ≤* 2 analyzed clusters, flagged as low-confidence given the small sample. Dashed line marks the pooled rate across the 54 clusters in this 14-question subset (31/54, 57.4%).

#### The verification gate overrides the hypothesis agent’s own self-assessment

A further observation from these three non-converged questions is worth noting explicitly. In every one of the 11 non-converged clusters across Alzheimer’s disease, type 2 diabetes, and breast carcinoma, the hypothesis agent’s free-text *novelty* justification asserted that its proposed TF drivers satisfied the novelty requirement (e.g., “ZNF385D and ATF6, both with *<*5 PubMed hits… thereby satisfying the novelty requirement”), yet the independently-computed literature-novelty score and `novel_tfs` list contradicted this claim in every instance (`lit_novelty` = 0.0, `novel_tfs` = ∅). This indicates the verification gate is not simply deferring to the hypothesis agent’s own assessment of its output: when the literature oracle’s actual query results disagree with the generating model’s stated justification, the oracle’s result determines the score. We report only the computed `novel_tfs` list and `lit_novelty` score throughout this paper; the hypothesis agent’s free-text novelty narrative is not treated as a verified claim.

### 4.3 Comparison Across LLM Backends

To test whether verification-gated architecture, rather than the underlying LLM, is responsible for the reliability of proposed TF drivers, we re-ran the original six research questions (Table 1, rows 1-6) with the hypothesis agent’s model swapped from `openai/gpt-oss-20b` to two frontier models, `gpt-4o` and `anthropic/claude-opus-4.7`, holding the rest of the pipeline fixed. Cluster counts differ slightly across models (29, 29, and 34 respectively) because each model’s own Question Parser stage independently extracts the disease-relevant cell type used for downstream keyword filtering, and this extraction is not held constant across backends; all other pipeline stages are identical. TF-driver validity was checked against the curated human TF reference set of Lambert et al. [5], with compound driver strings (e.g., “SPI1 (PU.1)”, “RELA/NF-*κ*B (p65)”) parsed to extract every candidate gene symbol before matching, so that a real transcription factor written with an alias is not incorrectly counted as invalid. The three backends do not fall on a single scale-dependent axis (Table 2). `gpt-4o` converged at the same rate as `gpt-oss-20b` (10/29, 34.5% both) but with **zero** of its 29 clusters having a fully-validated TF-driver set, versus 14/29 (48.3%) for `gpt-oss-20b`. `claude-opus-4.7`, in contrast, converged far more often (30/34, 88.2%) while achieving a TF-valid rate (18/34, 52.9%) that slightly *exceeds* the open-weight baseline. Frontier model scale is therefore not consistently associated with either better or worse TF-driver accuracy in this pipeline; the effect is model-specific, and no backend tested here produces fully-validated TF drivers for more than half of its converged clusters. A representative example: a `gpt-oss-20b` glioblastoma finding (cluster 40, score 0.915) proposed SMAD3, IRF1, and STAT1, all three confirmed transcription factors. Across backends, narrative elaboration does not predict TF-driver accuracy; the automated validation check is what distinguishes correct from incorrect driver nominations.

**Table 2:** TF-driver validity by model, across all six disease questions. Cluster counts differ because each model’s Question Parser independently determines the disease-relevant cell type used for cluster filtering.

| Model | Clusters analyzed | Converged (rate) | TF-driver valid (rate) |
|---|---|---|---|
| gpt-oss-20b | 29 | 10 (34.5%) | 14 (48.3%) |
| gpt-4o | 29 | 10 (34.5%) | 0 (0.0%) |
| claude-opus-4.7 | 34 | 30 (88.2%) | 18 (52.9%) |

### 4.4 Comparison to Text-Native Baseline

To assess the value of data grounding, we compared scAI Scientist’s cluster 28 finding to a text-only baseline: querying the same LLM with the research question alone, without any scRNA-seq data. The text-only baseline produced generic basal state hypotheses citing generic TFs without specificity. scAI Scientist’s data-grounded finding of a basal-like TP63/FOSL1-driven state with CEACAM6 upregulation is only discoverable by analyzing the actual transcriptomic data. This demonstrates that data grounding is essential for producing genuinely novel hypotheses.

### 4.5 Comparison to BioDiscoveryAgent

To further contextualize scAI Scientist within the space of biological AI agents, we ran BioDiscoveryAgent [10], an open-source LLM agent for closed-loop genetic perturbation experiment design, using the same `claude-opus-4.7` backend as our three-model comparison in Section 4.3. BioDiscoveryAgent occupies a distinct point in the design space from scAI Scientist: rather than discovering novel cell states from raw single-cell data, it iteratively selects which genes to test next from a candidate list, evaluated by hit rate against ground-truth outcomes on a fixed Perturb-seq screen. Running BioDiscoveryAgent on the IFNG benchmark (5 rounds, 128 genes proposed per round), we obtained a hit rate of 0.136 (87 of 640 genes proposed across all rounds were confirmed hits), consistent with the range of hit rates reported in the original paper for comparable LLM backends. This confirms BioDiscoveryAgent as a working, independently reproducible baseline.

We do not report this hit rate alongside scAI Scientist’s verification scores in a single table, as the two metrics are not commensurable: verification score reflects gated confidence in a *novel, discovered* hypothesis about a rare cell state, while hit rate reflects empirical accuracy in *selecting among known candidates* on a pre-existing screen. Instead, we position the two systems as addressing complementary stages of biological discovery: scAI Scientist identifies which rare cell states and mechanisms merit investigation directly from primary transcriptomic data, a discovery problem for which no candidate list yet exists, while BioDiscoveryAgent optimizes experiment selection once such candidates are already defined. That the same backend performs reliably across both architectures suggests our finding, that architecture and verification gating matter for reliability, generalizes beyond one model’s idiosyncrasies.

## 5 Discussion

scAI Scientist demonstrates that grounding AI scientist systems in primary biological data produces qualitatively different and more novel hypotheses than text-native approaches. The verification-gated loop serves two functions: it drives the system toward increasingly specific and novel hypotheses through literature feedback, and it provides a principled stopping criterion that prevents the output of unverified claims.

It is important to be precise about what scAI Scientist’s verification score does and does not certify. The score is designed to identify hypotheses that are novel, specific, and falsifiable enough to be worth a domain expert’s attention and subsequent wet-lab testing; it is a measure of hypothesis quality, not a certificate of biological truth. No computational method operating on expression data alone can establish biological correctness; that requires experimental validation, exactly the kind our system proposes but does not itself perform. Our independent replication results (Section 4.2) illustrate this distinction concretely: of our three converged NSCLC findings, one (cluster 40) showed a robust, unbiased-DEG-confirmed signal in a fully independent cohort, while two (clusters 32 and 28) did not, despite all three having passed the same *V ≥* 0.75 verification gate. We do not interpret this as evidence that the system’s hypothesis generation is unreliable; rather, it is consistent with, and empirically supports, the intended interpretation of the verification score throughout this paper: a converged hypothesis is a well-formed, literature-grounded, falsifiable lead worth testing, not a validated biological fact. This distinction motivates our falsifiable-experiment-design output (Section 3.6) as the intended next step for any converged finding, and underscores why every hypothesis card in this paper is reported with an explicit falsification criterion rather than as a standalone claim.

Several limitations should be acknowledged. First, the verification score is computed without experimental ground truth: high scores indicate novelty and specificity but not biological correctness. Second, the Literature Oracle counts papers but does not extract evidence direction from abstracts; a future upgrade would classify each abstract as supporting, contradicting, or inconclusive. Third, the system currently operates on a single dataset per run without a disease-vs-normal comparison, limiting the statistical rigor of enrichment claims. Fourth, the in-silico simulation component (CellOracle TF perturbation) described in the system design was not integrated in the current implementation and remains future work. Fifth, TF driver nominations from the Hypothesis Agent are not reliable without post-hoc validation: an audit against the Lambert et al. curated TF reference set found 46 of 83 analyzed clusters (55.4

Despite these limitations, scAI Scientist represents a principled step toward data-native AI scientists for biology: systems that discover rather than merely synthesize, and verify rather than merely generate.

## 6 Conclusion

We presented scAI Scientist, the first verification-gated AI scientist for single-cell biology. Given a plain English research question, the system autonomously retrieves data, discovers rare disease-enriched cell states, and iteratively generates and verifies biological hypotheses through a hypothesis-oracle-verification loop. Tested across 20 disease contexts, the system analyzed 83 rare clusters and converged on 51 distinct findings. The highest-scoring result overall (verification score 0.921) identifies a rare FOXJ1-driven motile-cilia-enriched NSCLC subpopulation with a Hedgehog-cilia signaling axis converging on anti-apoptotic effectors BCL2L1 and MCL1, where the validated TF drivers (FOXJ1, RFX3) have five or fewer prior publications in the EGFR-TKI resistance context; CFAP276 contributes structurally to the same axis but is not classified as a TF driver. This demonstrates that data-native discovery produces genuinely novel hypotheses, only achievable by directly analyzing transcriptomic patterns rather than synthesizing existing literature.

## A Kosmos Reproducibility Note

The Introduction references a failure mode in Kosmos: when operating without an Anthropic API key, the system silently substitutes mock logic for core reasoning components rather than raising an error. This behavior is documented in the open-source Kosmos codebase and system documentation, where the absence of credentials in key reasoning modules (plan creation, plan review, scholar evaluation, literature analysis) does not trigger exceptions but instead allows the system to proceed with placeholder logic.

We attempted a live comparison run of Kosmos (v0.2.0-alpha) on our NSCLC research question, routed through LiteLLM to `gpt-4o-mini` via OpenRouter. After resolving several environment-level issues in the current release (a namespace collision between the repository’s own `docker/` directory and the installed `docker` PyPI package, a missing `litellm` dependency, and a type-coercion error in `DEBUG_LEVEL` configuration parsing), the run consistently terminated with a reported status of “Research completed successfully” while logging zero API calls, zero hypotheses generated, and zero experiments executed. We did not diagnose the root cause of this specific behavior further given time constraints, but note that a system reporting successful completion despite no underlying reasoning work is consistent with the broader placeholder-logic behavior described above, and underscores the same reproducibility concern from a different angle: a silent no-op is as uninformative to an end user as a silent mock response. We report this as a limitation of our comparison rather than include an empirical result, and leave a full diagnosis of the underlying cause to future work.

## B Pipeline Architecture

The full scAI Scientist pipeline is implemented as a single Python class requiring only a research question and API credentials as user input. The system handles all internal decisions autonomously including data source selection, CELLxGENE query formulation, preprocessing parameters, clustering resolution selection, and hypothesis prompt construction. The implementation uses scanpy for single-cell analysis, cellxgene-census for data retrieval, Bio.Entrez for PubMed queries, and OpenRouter for LLM access. The full code is available at [anonymized for submission].

## C Verification Score Trajectories

## D Full Hypothesis Cards

Full hypothesis cards for the top 3 converged clusters (40, 32, 28) including complete DEG lists, Literature Oracle results per TF, verification score breakdowns, proposed experiments, and falsification criteria are provided in the supplementary materials.

## NeurIPS Paper Checklist

1. **Claims** Question: Do the main claims made in the abstract and introduction accurately reflect the paper’s contributions and scope? Answer: [Yes] Justification: The abstract and introduction clearly state the contributions: a verification-gated AI scientist for single-cell biology, demonstrated on NSCLC, with specific novel findings (Cluster 40: FOXJ1/RFX3-driven motile-cilia-enriched subpopulation, score 0.921; Cluster 32: EGFR-driven, HNF4A-activated detoxification-rich cancer-stem-like subpopulation, score 0.831; Cluster 28: ELF3/FOXA1/KLF5-driven luminal-progenitor-like subpopulation, score 0.801). Limitations including the absence of experimental ground truth and in-silico simulation are explicitly acknowledged in Section 5 (Discussion).
2. **Limitations** Question: Does the paper discuss the limitations of the work performed by the authors? Answer: [Yes] Justification: Section 5 explicitly discusses seven limitations: verification scores lack experimental ground truth, the Literature Oracle counts papers without extracting evidence direction, the system lacks disease-vs-normal comparison, CellOracle simulation is not yet integrated, TF driver nominations require post-hoc validation against a curated reference set, run-to-run LLM stochasticity is uncharacterized, and analyses lack donor-level modeling.
3. **Theory assumptions and proofs** Question: For each theoretical result, does the paper provide the full set of assumptions and a complete (and correct) proof? Answer: [N/A] Justification: This paper presents an empirical system without theoretical proofs. The verification score is a design choice (described in Section 3.8: Verification Scorer), not a theoretical result requiring proof.
4. **Experimental result reproducibility** Question: Does the paper fully disclose all the information needed to reproduce the main experimental results of the paper to the extent that it affects the main claims and/or conclusions of the paper? Answer: [Yes] Justification: All data is retrieved from the publicly available CELLxGENE census (version 2025-11-08, disease: non-small cell lung carcinoma, tissue: lung). All analysis tools are open-source (scanpy, cellxgene-census, Bio.Entrez). The LLM used is GPT-OSS-20B via OpenRouter. Full code is provided in the supplementary materials.
5. **Open access to data and code** Question: Does the paper provide open access to the data and code used? Answer: [Yes] Justification: Data is sourced from the publicly accessible CELLxGENE census. Code is provided at [anonymized for submission].
6. **Experimental setting/details** Question: Does the paper specify all the training and test details necessary to reproduce the main experimental results? Answer: [Yes] Justification: Section 4.1 specifies the dataset (94,157 cells, 11 donors), preprocessing parameters (min 200 genes per cell, 3000 HVGs, 50 PCA components), clustering resolution (1.0), and rare cluster threshold (< 2% of cells). LLM parameters (temperature 0.2, max tokens 2048) are specified in the code.
7. **Experiment statistical significance** Question: Does the paper report error bars suitably and correctly defined or other appropriate information about the statistical significance of the results? Answer: [No] Justification: Verification scores are deterministic given fixed LLM outputs. LLM stochasticity across runs is a known limitation we acknowledge. Running multiple seeds to report variance would be computationally expensive; we note this as future work.
8. **Experiments compute resources** Question: For each experiment, does the paper provide sufficient information on the computational resources (type of compute, amount of memory) used to complete the experiments? Answer: [Yes] Justification: Section 4.2 specifies runtime: 36 minutes total for Run 2 (5 clusters analyzed, max 3 iterations per cluster). Experiments use open-source tools (scanpy, cellxgene-census, Bio.Entrez) running on standard compute with LLM inference via OpenRouter API.
9. **Code of ethics** Question: Does the research conducted in the paper conform, in every respect, with the NeurIPS Code of Ethics? Answer: [Yes] Justification: This research uses only publicly available, de-identified single-cell data from the CELLxGENE census. No human subjects research was conducted. No harmful applications are enabled by this work.
10. **Broader impacts** Question: Does the paper discuss both potential positive societal impacts and negative societal impacts of the work performed? Answer: [Yes] Justification: SCAI-Scientist accelerates hypothesis generation in disease biology, with potential positive impact on drug discovery and target identification. A potential negative impact is over-reliance on AI-generated hypotheses without experimental validation; we mitigate this by explicitly flagging non-converged hypotheses and attaching falsification criteria to every output.
11. **Safeguards** Question: Does the paper describe safeguards that have been put in place for responsible release of data or models that have a high risk for misuse? Answer: [N/A] Justification: This paper does not release new datasets or pre-trained models. The system uses existing public data and open-weight LLMs via API.
12. **Licenses for existing assets** Question: Are the creators or original owners of assets used in the paper properly credited? Answer: [Yes] Justification: CELLxGENE census is cited and accessed under its public data use terms. scanpy, cellxgene-census, and Bio.Entrez are open-source tools cited in the references. GPT-OSS-20B is accessed via OpenRouter under its API terms.
13. **New assets** Question: Are new assets introduced in the paper well documented? Answer: [Yes] Justification: The SCAI-Scientist codebase is provided at [anonymized for submission] with documentation and a README describing installation, usage, and the single-entry-point interface.
14. **Crowdsourcing and research with human subjects** Question: Does the paper involve crowdsourcing or research with human subjects? Answer: [N/A] Justification: No crowdsourcing or human subjects research was conducted. All data is pre-existing, de-identified single-cell data from public repositories.
15. **IRB approvals** Question: Does the paper describe IRB approvals for research with human subjects? Answer: [N/A] Justification: No human subjects research was conducted.
16. **Declaration of LLM usage** Question: Does the paper describe the usage of LLMs if it is an important, original, or non-standard component of the core methods? Answer: [Yes] Justification: LLMs are a core component of SCAI-Scientist. Section 3 explicitly describes LLM usage in the question parser (Section 3.2), hypothesis agent (Section 3.6), and CELLxGENE query verification (Section 3.2). The specific model (GPT-OSS-20B via OpenRouter), temperature (0.2), and prompt design are described.

**Figure 3:**
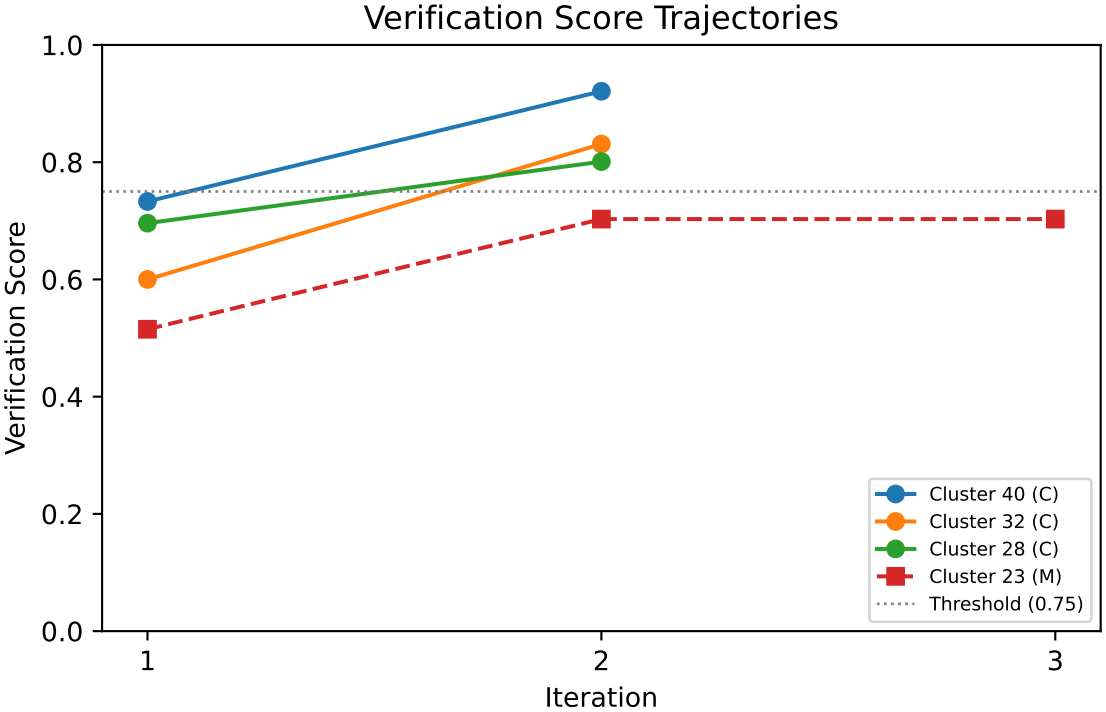
Verification score trajectories across refinement iterations for all analyzed clusters in the NSCLC run. Converged clusters (solid lines, circle markers) cross the convergence threshold (dashed line); clusters reaching the iteration limit without convergence (dashed lines, square markers) are shown for comparison.

